# Vesicle deformation driven by α-Synuclein binding and osmotic stress

**DOI:** 10.64898/2026.12.03.770998

**Authors:** Xiaoyan Liu, Katarzyna Makasewicz, George Attard, Sara Linse, Håkan Wennerström, Emma Sparr

**Affiliations:** Key Laboratory of Applied Surface and Colloid Chemistry (Ministry of Education), School of Chemistry and Chemical Engineering, Shaanxi Normal University, 710062 Xi’an, China; Division of Physical Chemistry, Department of Chemistry, Lund University, 22100 Lund, Sweden; Institute of Materials, École Polytechnique Fédérale de Lausanne (EPFL), Lausanne 1015, Switzerland; Biochemistry and Structural Biology, Department of Chemistry, Lund University, Lund SE 22100, Sweden

**Keywords:** membrane bending, assymmetric protein binding, osmotic gradient, small and giant vesicles, spontaneous curvature

## Abstract

Shape transformations in cellular membranes are fundamental to biological processes, including vesicle trafficking and cell division. In this study, we investigate how the interaction between the Parkinson’s disease-associated protein α-Synuclein (αSyn) and lipid membranes alters the way vesicles are reshaped in response to osmotic stress. We show that unilamellar vesicles with αSyn bound symmetrically to both sides of the membrane respond to hypertonic osmotic stress in a qualitatively similar manner to vesicles without any bound protein, whereas vesicles with asymmetrically bound αSyn exhibit markedly different behavior. The morphological changes induced by protein binding and osmotic imbalance depend strongly also on vesicle size. For small unilamellar vesicles (SUVs), the response to osmotic imbalance is quantitatively consistent with predictions from the Helfrich bending-energy model. Analysis of the size-dependent collapse shows that symmetric αSyn binding increases the membrane bending rigidity by approximately a factor of two. In contrast, asymmetric αSyn binding generates positive spontaneous curvature and promotes prolate deformation, with larger SUVs being more susceptible to deformation than smaller ones. Giant unilamellar vesicles (GUVs) exhibit a distinct response: asymmetric αSyn binding leads to local membrane remodeling and tubulation under osmotic stress rather than the global shape transformations observed for SUVs. Overall, our results demonstrate that the interplay between protein-binding symmetry, membrane rigidity, osmotic stress, and vesicle size governs αSyn-induced membrane deformation. These findings are explained within a unified physical-chemistry framework that captures the mesoscopic consequences of αSyn-membrane interactions, thereby integrating and extending previous studies of individual facets of this problem.

## INTRODUCTION

Cellular membrane morphological change plays important roles in the formation of endocytic buds, filopodia, and tubulation^1, 2^ as well as vesicle fusion and fission^2, 3^. These processes are crucial for biological functions, including vesicle trafficking^4, 5^ and cell division^6^. Membrane morphological changes can be induced by the patchy organization of lipids and proteins or by protein binding to only one leaflet of the membrane, the latter being referred to as asymmetric binding^3, 7^. The resulting heterogeneity can generate membrane bending and deformation, and the specific nature of this morhological change depends on structural features of the bound protein including wedge-like amphipathic helices^8^ and crescent-shaped scaffolds^9^. Notably, some proteins that are intrinsically disordered (IDPs) in solution can undergo structural ordering when binding to lipid membranes. For example, α-Synuclein (αSyn) is a neuronal protein that interacts with lipid membranes and adopts an amphipathic α-helix upon binding to negatively charged lipid membranes^10^. Such membrane-induced folding is thought to enhance the protein’s ability to associate with and reorganize membranes. Endocytic remodeling proteins such as amphiphysin and endophilin likewise contain disordered regions that fold into α-helices upon membrane association and, together with their BAR domains, contribute to membrane bending and tubulation^11, 12^. It is also noteworthy that most biological membranes are intrinsically asymmetric in lipid and protein composition between their two leaflets^13^ ^14^, a feature that underlies numerous cellular functions and affects the membranes to curvature, fission, and fusion.

αSyn is highly enriched at presynaptic terminals and has been associated with neurotransmitter release and synaptic vesicle recycling^15, 16^. The interaction of αSyn with membranes is modulated by the physicochemical environment, including membrane composition^17^, ionic strength^18^ and lipid phase behavior^19^. The membrane-binding region that can form an amphipathic helix comprises the N-terminal 100 residues of αSyn including from the very N_terminus and up to the hydrophobic so-called non-amyloid-β-component (NAC) region^10^. Protein binding may induce vesicle deformation across a large range of conditions^20, 21^, and these shape changes might modulate key biological processes, such as synaptic vesicle recycling^22^. In addition, alterations in αSyn–membrane interactions may drive the shift from its normal membrane-bound conformation to disease-associated amyloid aggregates^22,23^ ^19^.

Biological membranes can adapt to external environmental changes, such as osmotic imbalance^24, 25^ or temperature changes^26^, by reorganizing their molecular components or altering their shape. An osmotic imbalance between the extracellular and intracellular environments drives water transport across membranes and can promote membrane deformation such as tubulation, fission, and fusion^24, 27^. Under hypotonic conditions, the lipid vesicles will swell due to water influx, and ultimately burst^28, 29^. In contrast, hypertonic conditions can cause vesicle deflation, leading to morphological transitions from spherical shapes to prolate, oblate or stomatocyte-like geometries^25, 30^. Osmotic stress can also affect cellular function and may occur under normal physiological conditions or in association with pathological states^31^.

In this study, we ask how αSyn binding, either asymmetrically to one leaflet or symmetrically to both, shapes vesicle morphology and modulates responses to osmotic gradients, and to what extent these effects depend on vesicle size. We studied the effects of protein binding in model systems composed of small unilamellar vesicles (SUVs, 10 to 75 nm radius) or giant unilamellar vesicles (GUVs, 2.5 to 6 µm radius), spanning the size range from small transport vesicles to large organelles. Vesicles were prepared from a mixture of 1,2-dioleoyl-sn-glycero-3-phosphocholine (DOPC) and 1,2-dioleoyl-sn-glycero-3-phospho-L-serine (DOPS) in a 7:3 molar ratio, providing 30% negative charge typical of the inner plasma-membrane leaflet. Because DOPC and DOPS are fully miscible in the fluid lamellar phase, this model system isolates the effects of direct protein–membrane interactions from effects of higher membrane complexity. αSyn effects on SUV shape and size were analyzed by cryo-transmission electron microscopy (cryo-TEM), and αSyn-induced GUV deformation was monitored by confocal laser scanning microscopy (CLSM). These combined approaches uncover a multifaceted relationship between αSyn binding, membrane symmetry, vesicle size, and osmotic stress. We capture these effects within a unified physical-chemistry framework that describes the mesoscopic consequences of αSyn–membrane interactions, integrating and extending insights from previous studies of individual facets of this problem.

## RESULTS

### Observations of small vesicle deformations induced by αSyn binding and osmotic imbalance

Vesciles composed of DOPC/DOPS (molar ratio 7:3) were suspended in a buffer solution (10 mM MES, pH 5.5). To achieve asymmetric binding, the protein was added in monomeric form to the pre-formed vesicles, while for the samples with symmetric protein binding, the vesicles were instead formed in the presence of the monomeric protein. Vesicles were then subjected to a hypertonic osmotic imbalance by adding glucose to the bulk solution surrounding the vesicles. For vesicles with asymmetric αSyn binding the lipid-to-protein molar ratio (L/P) was set to 200, corresponding to conditions where the outer membrane is saturated with protein and, there is only a very low concentration of free protein in the solution^32^. For the samples with symmetric protein binding, we investigated samples at two different ratios, L/P 200 and L/P 100. The estimated amount of αSyn per membrane area of the symmetric case (L/P 100) is then the same as the asymmetric case (L/P 200), assuming that the vesicles are unilamellar and impermeable to the protein^33^.

Figures 1 and S1 present representative cryo-TEM images of SUVs with and without αSyn, while Figure 2 summarizes the quantitative analysis of the predominant vesicle morphologies across all experimental conditions. Most SUVs are unilamellar with sizes ranging between 10-75 nm in radius. For both the pure lipid vesicles (Figure 1d) and the vesicles with symmetric αSyn binding (Figure 1f), the dominant vesicle morphology is spherical. This is in clear contrast to vesicles with asymmetric αSyn binding, which exhibit a prolate morphology (Figure 1b), consistent with previous studies^32^. When the vesicles are exposed to an osmotic gradient after adding glucose to the outside solution, the dominant morphologies for both the αSyn-free vesicles (Figure 1e) and the vesicles with symmetric αSyn binding (Figure 1g) appear either as bowl-like or as “double rings” (+ and # in Figure 1e,g). These objects are both interpreted as collapsed vesicles with stomatocyte morphologies but viewed from different angles^34^. The vesicles with symmetric protein binding are slightly more deformed at the higher L/P ratio (Figure 2d, S1). The vesicles with asymmetric αSyn binding remain predominantly prolate shaped when exposed to an osmotic gradient (Figure 1c), exhibiting a distinctly different response compared to those with symmetric protein binding. Although the ratio between the long and short axis of the prolates (aspect ratio) for both isotonic and hypertonic conditions covers a wide range, the number of vesicles with aspect ratio > 3 appears to increase in systems exposed to the hypertonic osmotic gradient (Figure 1b,c, Figure S2).

**Figure 1.**
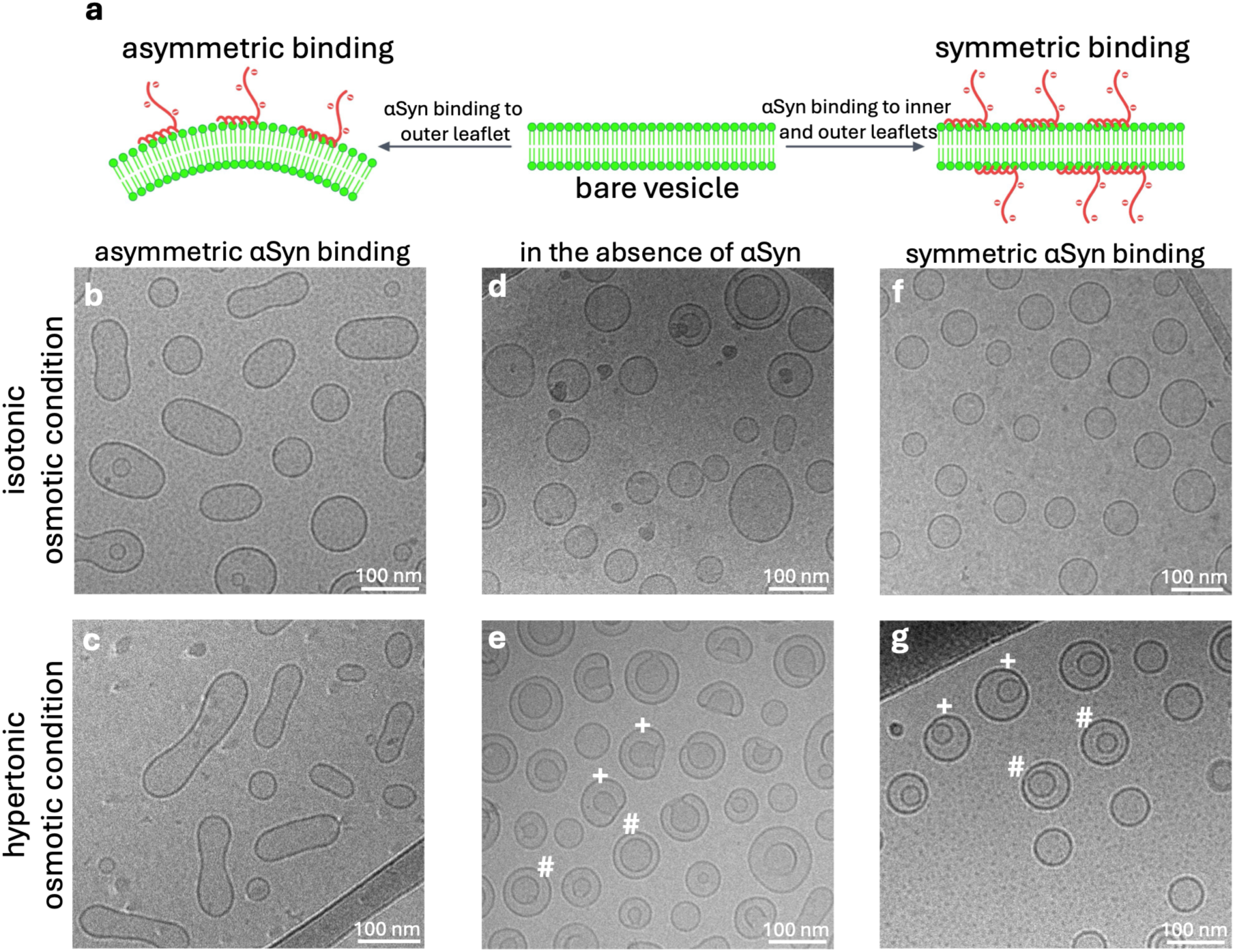
Schematic illustration of DOPC/DOPS vesicle deformation upon asymmetric or symmetric αSyn binding to the lipid membrane at either isotonic or hypertonic osmotic conditions (a). Cryo-TEM images showing the vesicle morphologies resulting from αSyn binding to DOPC/DOPS SUVs (b,d,f) and from exposure to a hypertonic osmotic gradient of 0.3 atm (c,e,g). Effect of the osmotic gradient on SUVs with αSyn binding to the outer leaflet (asymmetric αSyn binding, L/P 200) (b,c), SUVs in the absence of αSyn (d,e), and DOPC/DOPS SUVs with aSyn binding to both the inner and outer leaflets (symmetric αSyn binding, L/P 100 corresponding to the same amount of protein per accessible membrane area as for the asymmetric binding case) (f,g). Bowl-like and double ring vesicles are marked in + and #, respectively.

**Figure 2.**
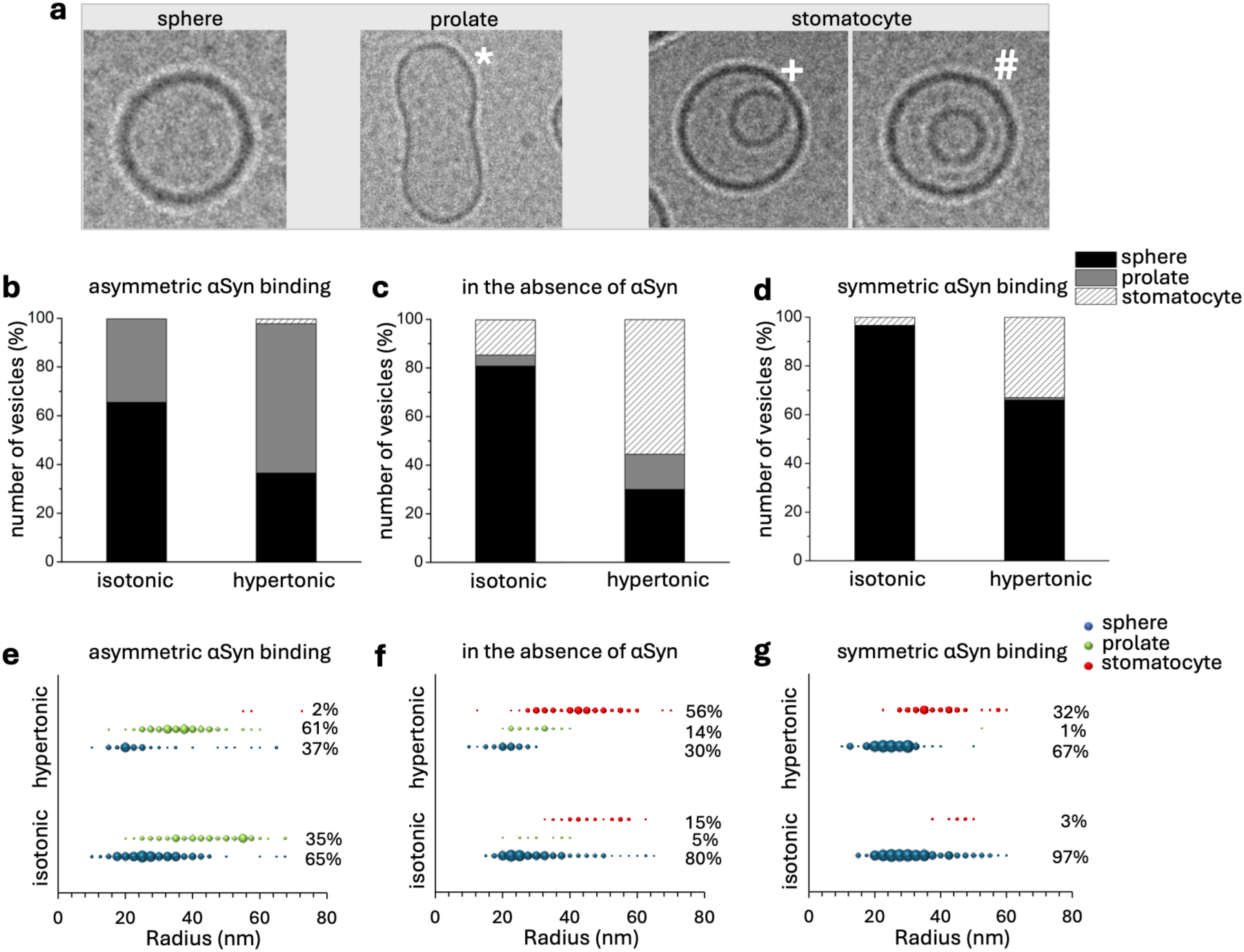
Cryo-TEM images showing examples of spherical, prolate, stomatocyte (bowl-like and double rings shape) SUVs (a). Shape distribution of DOPC/DOPS vesicle with αSyn binding to the outer leaflet (asymmetric αSyn binding) (b), the DOPC/DOPS vesicle (c), and DOPC/DOPS vesicle with αSyn binding to both the inner and outer leaflets (symmetric αSyn binding) (d) in the isotonic and hypertonic osmotic gradient of 0.3 atm. The size distribution of the SUVs with sphere (blue bubbles), prolate (green bubbles) or stomatocyte (red bubbles) shape for the vesicle with asymmetric αSyn binding (e), the DOPC/DOPS vesicle (f) and the vesicle with symmetric αSyn binding (g) in the isotonic and the hypertonic osmotic condition. Panels e-f provide the radius of the estimated original spherical vesicles, as recalculated from the vesicle surface area of different shapes (Eqs. S1,3,5-13). The size of the bubbles corresponds the number of the vesicles. For each system 200 vesicles were included in the analysis.

To assess the effect of αSyn on vesicle morphology, we classified the vesicles into spherical, prolate, or stomatocyte shapes (Figure 2a). The prolate category also includes vesicles that are deformed or exhibit a waist. A small number of vesicles assigned to the spherical group may in fact be prolate, as a prolate vesicle viewed along its long axis cannot be distinguished in 2D cryo-TEM images. The quantitative analysis in Figure 2b–d (based on approximately 200 vesicles per condition) confirms the trends observed in Figure 1b–g. This analysis further shows that the samples contain vesicles of a wide range of morphologies. Some vesicles appear deformed even in the bare, isotonic control, likely reflecting artifacts from water evaporation during cryo-TEM grid preparation^20, 35^.

### Deformation of small unilamellar vesicles depends on vesicle size

We analyzed the distribution of shapes among SUVs of different sizes. From the cryo-TEM images, we estimated the membrane area of the corresponding undeformed vesicles, reflecting their pre-osmotic-gradient state, and derived their radius from this area (Figure 2e-g). Detailed descriptions of the analysis and the assumptions used to obtain the estimated areas are given in the method section and in supporting information (Eqs. S1,3,5-13). Based on the analysis of 200 SUVs per condition (Eq. S14), the average membrane area per vesicle remains constant despite vesicle deformation (Figure S5), supporting the consistency of the geometrical analysis under the assumption that no significant fusion or fission events occurred in the samples^20^.

From the analysis of the bare vesicles with no adsorbed protein (Figure 2f), we conclude that primarily the larger SUVs deform in response to an osmotic gradient. SUVs with radii below 30 nm show no detectable deformation and remain spherical. Similar behavior was observed for SUVs with symmetric αSyn binding (Figure 2g), although the threshold radius below which they remain spherical is slightly higher (ca. 40 nm) compared to the bare vesicles. This higher threshold may result from increased membrane bending rigidity induced by the bound protein^36, 37^. For SUVs with asymmetric αSyn binding, the number of spherical vesicles decreases under hypertonic conditions, and most of the remaining spherical vesicles are small with a radius < 25 nm (Figure 2e). Furthermore, the average aspect ratio of the prolate vesicles increases from 2.2 ± 0.2 to 3.6 ± 0.5 (Figure 1b,c and Figure S2).

### Stomatocyte shape at different membrane compositions and ionic strength

The stromatocyte morphology arises from a reduction in the internal volume of spherical vesicles, and in this state it can be described by the distance between the two apposed bilayer membranes in the resulting bowl-shaped structure. The analysis of stromatocytes formed under different conditions (Figure 3) shows that these membranes cannot approach each other arbitrarily closely, indicating a limiting minimum bilayer–bilayer spacing.

**Figure 3.**
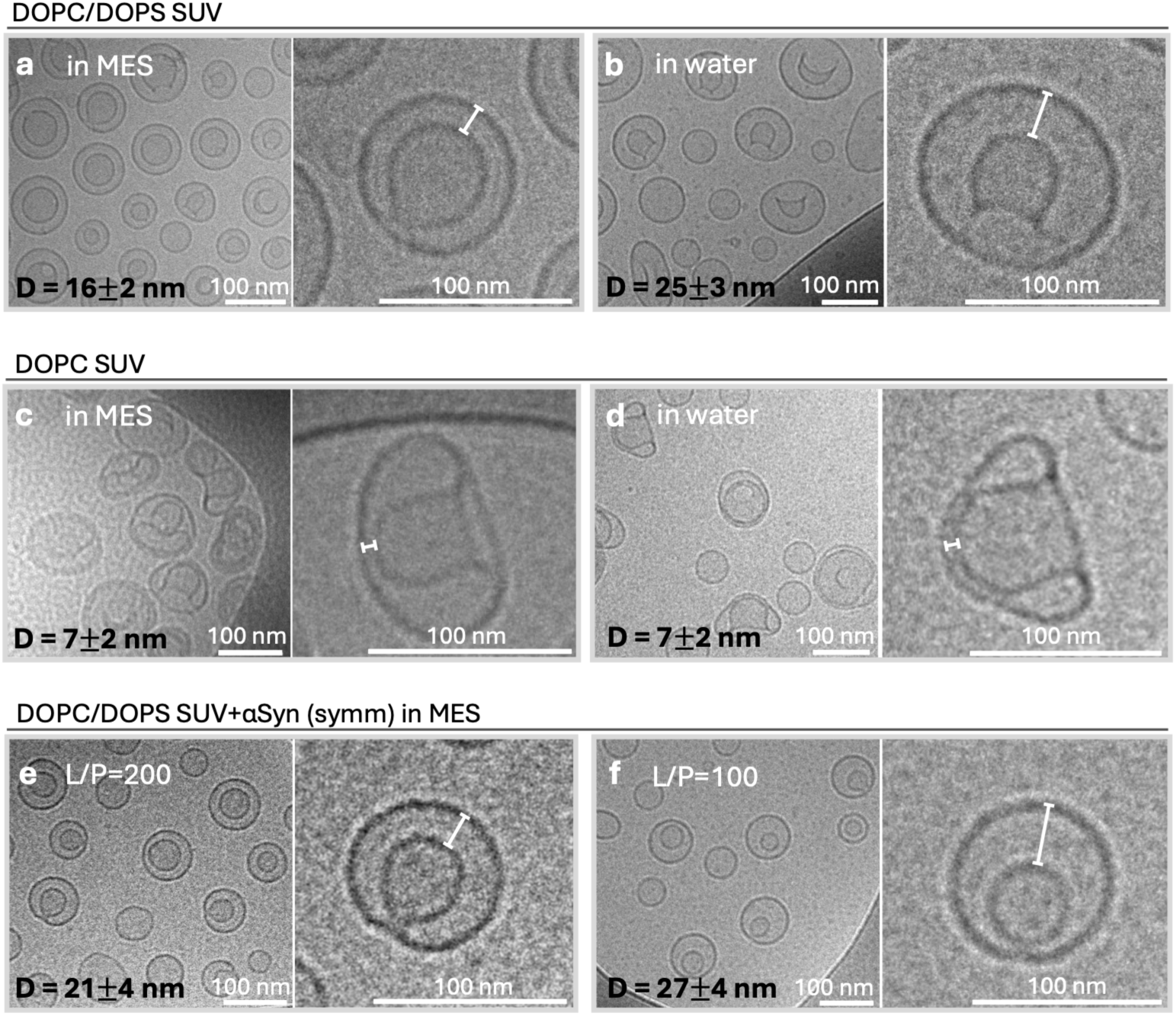
Cryo-TEM images of SUVs composed of DOPC and DOPS (DOPC/DOPS SUVs, molar ratio 7:3) prepared in 10 mM MES buffer or water and then exposed to the hypertonic condition by adding glucose in the outside solution (a,b), SUVs composed of DOPC prepared in 10 mM MES buffer or water and then exposed to the hypertonic condition by adding glucose in the outside solution (c,d), and the DOPC/DOPS SUVs with symmetric αSyn binding which the SUVs prepared by mixing the lipids and αSyn proteins with a lipid to protein ratio of 200 and 100 in 10 mM MES buffer (pH = 5.5) and then exposed to the hypertonic condition by adding glucose in the outside solution (e,f). The average distance (D) between the bilayers was measured from 20 vesicles for each system. The distance was measured at the marked position corresponding to the bottom of the bowl-like shape.

For bare DOPC/DOPS vesicles, this minimum distance was measured as 16 ± 2 nm, which is consistent with the expected range of electrostatic interbilayer repulsion at this ionic strength (I ≈ 2 mM)^38^. When the range of the electrostatic repulsion was increased by removing the buffer to reduce electrostaic screening (Figure 3b), the corresponding distances were consistently increased. When the repulsive force was instead decreased by lowering the surface charge through the elimination of anionic lipids (Figure 3c,d), the corresponding distances consistently decreased. Finally, for the vesicles with symmetric αSyn binding (L/P = 200 and 100) (Figure 3e,f) the corresponding interbilayer separations were larger than those of the bare vesicles under the same solution conditions. This increase is likely due to a slightly higher net charge, with charges positioned further from the protein-covered surfaces. The interbilayer separation increased slightly when the L/P ratio was reduced, which may reflect differences in protein surface density and binding mode under the conditions with different amounts of available membrane surface^32, 39, 40^.

### Observations of giant vesicle deformation induced by αSyn binding and osmotic imbalance

Having established the effect of αSyn on SUVs we performed experiments on GUVs under the same set of conditions. Figure 4 presents representative CLSM images of unilamellar GUVs where the lipid membrane contains a small amount (0.5 mol%) of a fluorescent lipid analogue (Oregon Green 488, green), and αSyn is labelled with a red fluorescent probe (Alexa Fluor 647). Figure 4a,c,e shows that all vesicles appear spherical at isotonic osmotic conditions, irrespectively of symmetric or asymmetric protein binding. For the case when the protein is present during the formation of the vesicles (symmetric αSyn binding), we observed a strong increase in the number of multilamellar vesicles (Figure S3). Hence in our analysis we distinguish between unilamellar and multilamellar vesicles and and focus exclusively on the behavior of the unilamellar population.

**Figure 4.**
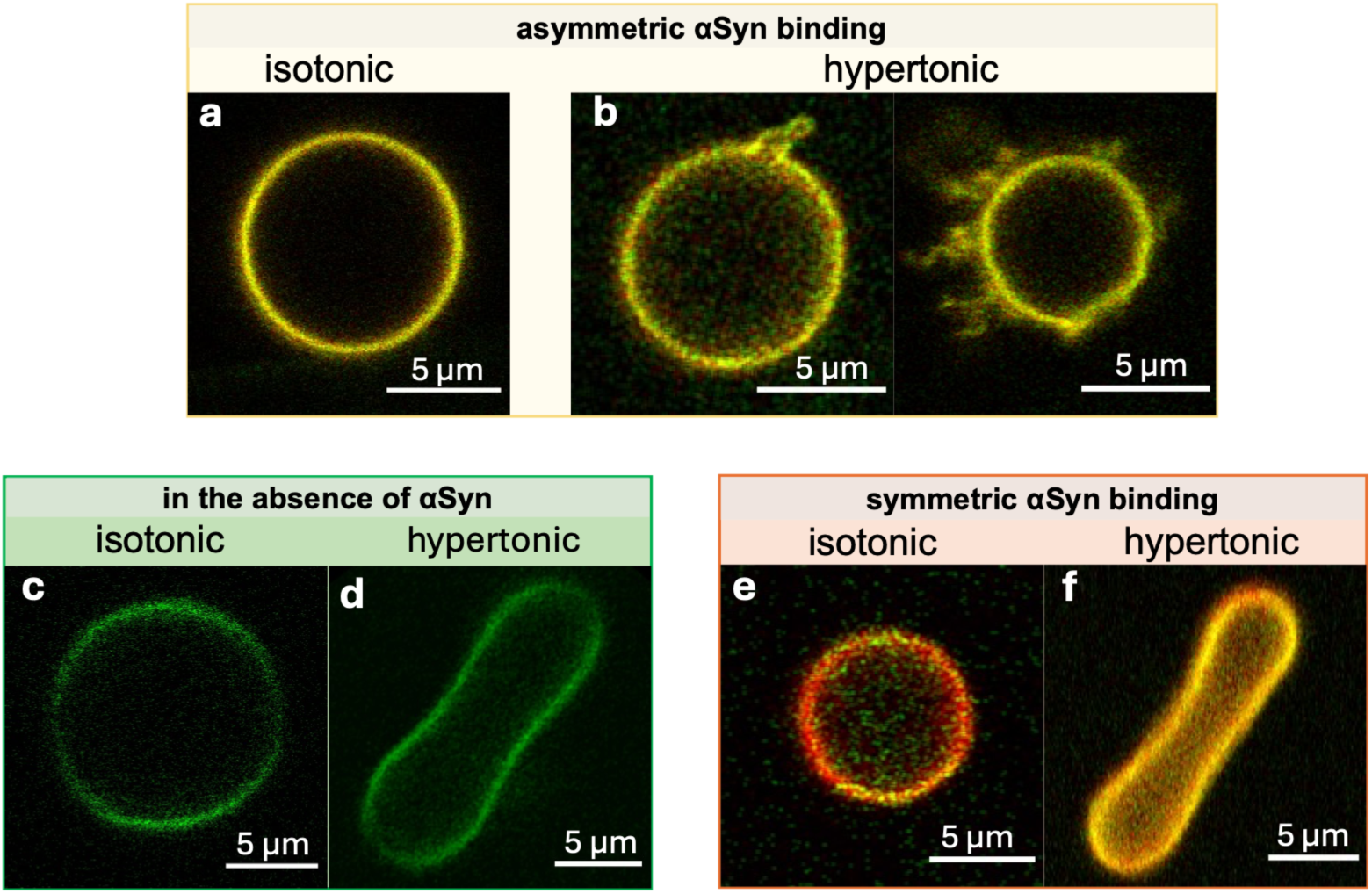
2D CLSM images of GUVs composed of DOPC and DOPS (DOPC/DOPS GUV, molar ratio 7:3, green), and the GUV with asymmetric αSyn (red) binding and symmetric αSyn binding, exposed to the isotonic (c,a,e) and hypertonic (d,b,f) osmotic condition, respectively. The temperature was kept constant at 37 °C. The figure shows representative images for the different conditions but does not depict the same vesicle at different steps of the experiments.

When these GUVs were exposed to a hypertonic osmotic gradient by adding glucose to the outside solution (corresponding to 0.3 atm), the result was in all cases a reduction in the vesicle internal volume albeit with varying vesicle morphologies. For the bare GUVs and the GUVs with symmetric αSyn binding, the exposure to an osmotic gradient lead to vesicles deforming to a prolate shape. This is consistent with previous findings for single-component lipid vesicles in pure water or buffer^3, 25^. By contrast, when αSyn was present on one side of the lipid bilayer only, vesicles retained their overall spherical shape, but with local membrane deformations consisting of budding or tubulation (Figure 4b, Figure S4). The average diameters of the tubules were below the resolution limit of the microscope (< 0.5 µm).

### Theoretical considerations - bending free energy

To provide a quantitative interpretation of the vesicle morphological changes induced by αSyn binding and osmotic stress, we consider the theoretical framework of the Helfrich model of the associated bending energy. The response of vesicles to protein binding and osmotic stress depends on the elastic properties of the membrane. The bending free energy is to second order given by the Helfrich expression^36^

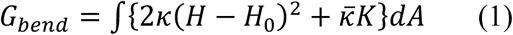

Here, *κ* is the bending rigidity of the membrane, *H* is its mean curvature, *H_0_* is the spontaneous curvature, *κ̄* is the saddle splay constant, *K* is the Gaussian curvature, and the integral runs over the area *A* of the bilayer envelope.

In the present analysis, we consider three membrane systems: the bare membrane, membranes with protein bound on both sides, and membranes with protein bound on one side only. Within this framework, the spontaneous curvature *H_0_* refers to the properties of the entire membrane, and is zero for both the bare bilayer and the bilayer with symmetrically bound protein, while it is nonzero in the case of asymmetric protein binding. We first consider the case of a neat lipid bilayer and that of a membrane with αSyn symmetrically bound to both leaflets. When considering a closed vesicle, the integral of the gaussian curvature is determined by the topology and the term contributes 4π*κ̄* per vesicle. When a symmetrical vesicle is exposed to an excess external osmotic pressure, it responds by reducing its volume. Zhong-can and Helfrich^41^ showed that in the absence of thermal excitations, a vesicle of radius *R* becomes mechanically unstable at an osmotic pressure

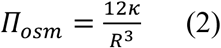

If the effects of thermal excitations are included, the collapse transition becomes continuous, but the threshold osmotic pressure is still given by Eq. (2)^42^. The relation shows that the collapse pressure decreases strongly with increasing vesicle radius. Furthermore, the volume of the vesicles is predicted to reduce until there is osmotic balance between inside and outside. This can be obtained by two different mechanisms depending on the circumstances. In the majority of the experiments described above, the vesicles were prepared in a 10 mM MES buffer at pH = 5.5, which generates an osmolarity ≈ 12 mM. In this case, the reduction in vesicle volume leads to an increase in the solute concentration inside the vesicle until the internal and external osmolarities are equal. For a buffer solution with 12 mM added glucose, the expected relative reduction of the volume is 12/(12+12) ≈ 0.5. In control experiments, pure lipid vesicles were prepared in nominally pure water (Fig 3b,d) with osmolarity < 0.01 mM. In this case, with virtually zero solute concentration inside the vesicles, the collapse is expected to halt when the interaction between internal monolayers generates an osmotic pressure that balances the external pressure.

When αSyn is introduced after vesicle formation, it binds exclusively to the outer leaflet, resulting in a compositional asymmetry beween the inner leaflet, which contains only lipids, and the outer leaflet that is decorated with a dense protein layer. This asymmetry can generate a positive spontaneous curvature, *H_0_* > 0^43^. For the case of asymmetric αSyn binding, the calculation by Zhong-can and Helfrich^41^ predicted a collapse at

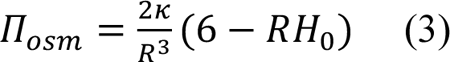

This expression shows that a positive spontaneous curvature reduces the osmotic pressure required to deform a vesicle of a given size. It also follows that when *RH_0_* > 6 the vesicle spontaneously deforms. Irrespective of the value of *H_0,_* vesicles under osmotic pressures are expected to deform and reduce the volume by a factor of approximately 0.5 at a conserved membrane area and given buffer concentrations. Seifert et al.^44^ have analysed how the vesicle shape varies with the volume ration *v* = *V*_final_/*V*_initial_ and the reduced spontaneous curvature *C_0_* = *H_0_* (*A*/4π)^1/2^ as shown in Figure 5.

**Figure 5.**
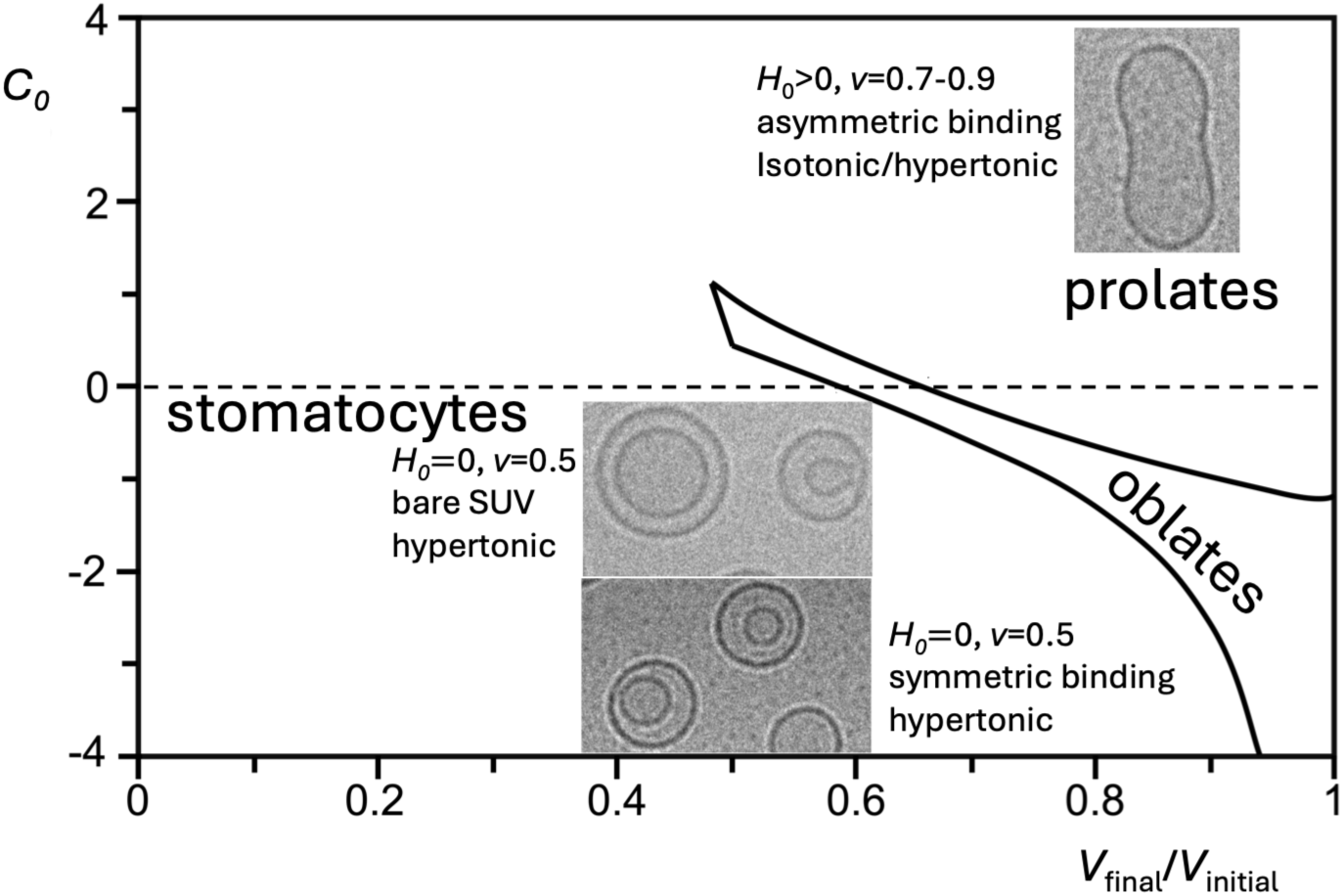
State diagram for predicted vesicle shape as a function of reduced volume (*v= V*_final_/*V*_initial_) and membrane-reduced spontaneous curvature (*C_0_*) adapted from from Seifert et al.^44^. The insert shows the cryo-TEM images of the bare SUVs, the SUVs with symmetric αSyn binding upon hypertonic osmotic condition, and the SUVs with asymmetric αSyn binding upon isotonic and hypertonic osmotic conditions.

## DISCUSSION

The combined results from Figures 1–2 and 4 show that the unilamellar vesicles with symmetric αSyn binding respond to the osmotic imbalance in a manner qualitatively similar to bare vesicles, whereas vesicles with asymmetric αSyn binding exhibit distinctly different behavior. This contrast holds for both small and the giant vesicles. However, the specific morphological changes induced by protein binding and osmotic imbalance vary substantially with vesicle size. We therefore first examine how symmetric and asymmetric αSyn binding influence vesicle morphology, and then address how these effects depend on vesicle size.

### Protein binding influences vesicle deformation

Binding of αSyn to the outer side of the membrane of unilamellar vesicles induces a compositional and charge asymmetry in the initially symmetric lipid bilayer. αSyn binds to anionic lipid membranes with high positive cooperativity, forming a relatively dense protein layer^23, 32^. Under the selected solution conditions, saturation of membrane binding corresponds to approximately 200 lipids per protein, which translates to about 1 αSyn per 70 nm^2^ membrane area. The α-helices of the membrane-bound protein are located in the upper acyl and lipid headgroup layer^10^ and can promote positive curvature^45^. Repulsive interactions between the extended C-terminal regions may further enhance local curvature, but this contribution does not appear to be essential, as vesicle deformation and tubulation are observed upon binding of C-terminally truncated αSyn, which retains only the amphipathic α-helical region.^46^ As a result, αSyn binding to a single leaflet generates positive spontaneous curvature, driving membrane deformation and giving rise to the prolate-shaped SUVs observed in Figure 1b,c. In contrast, bare membranes and those with symmetrically bound protein exhibit zero spontaneous curvature in conditions when lipids and proteins are uniformly distributed within and between the bilayer leaflets.

### Deformation of small vesicles exposed to an osmotic gradient

The SUV preparation method yields polydisperse vesicles, enabling the assessment of membrane deformation modulation by vesicle size (Figure 2). For the two cases of symmetrical membranes, i.e. the bare lipid bilayers and bilayers with αSyn bound to both leaflets, Eq. (2) predicts a scaling of the collapse pressure with the inverse cube of the radius. From Figure 2c we can estimate that 70% of the initially spherical vesicles have collapsed to a stomatocyte or prolate shape, while around 30% of the SUVs remain spherical. From Figure 2f it is concluded that the majority of the vesicles that remain spherical have radii ≤ 30 nm, suggesting a critical collapse radius of roughly 30 nm for bare vesicles. When the same analysis is applied to vesicles with symmetric protein binding (Figures 2d,g), the corresponding critical collapse radius is approximately 40 nm. Inserted into Eq. (2), these radii, under an osmotic gradient of 12 mM (0.3 atm), correspond to bending rigidities of about 17 K_B_T for the bare lipid membrane and 39 K_B_T for the membrane with symmetrically bound αSyn. Considering the uncertainties in the estimate of the collapse radius, the value of 17 K_B_T is consistent with reported values for POPC/POPG (65:35 molar ratio) bilayers^47^, which are compositionally similar to our model system but differ in acyl-chain composition and anionic lipid headgroup. A bending rigidity of the protein-covered bilayer around twice that of the bare membrane is robust finding, as systematic errors largely cancel when evaluating relative changes.

The analysis in Figure 5 predicts that for *H_0_* = 0 and a reduced volume of *v* = 0.5, collapsed vesicles adopt a stomatocyte shape, consistent with our observations (Figure 2c). A more precise estimate is not possible because the stomatocytes are observed at a random orientation with respect to their symmetry axis. Control experiments with no added buffer (Figure 3b) further support the conceptual analysis based on Eqs. (1) and (2) and Figure 5. In the absence of an internal buffer, the external osmotic pressure can only be balanced by the bilayer-bilayer interaction close to contact. Because a fraction of the lipids are charged, electrostatic repulsion between the inner monolayers counter balances the osmotic imbalance at an estimated separation of ca. 9 nm (Section 3 in SI). As shown in Figure 3d, the resulting volume reduction is much smaller for this case than for the examples in Figure 3a,b.

Figure 1b shows that asymmetric vesicles with αSyn bound only to the outer leaflet tend to form prolates even in the absence of an osmotic gradient. According to Eq. (3), spontaneous deformation is expected when *RH_0_* > 6. Thus, for a given spontaneous curvature, the model predicts a size-dependent instability, with larger vesicles being more susceptible to spontaneous deformation. Consistent with this prediction, Figure 2e shows a size dependence of the vesicle morphology, although the broad overlap between the size distributions of spherical and prolate vesicles prevents a precise determination of a critical radius and hence of *H_0_*. Interestingly, αSyn-induced membrane remodeling on similarly small length scales has been observed previously, including the formation of fissioned vesicles with radii below 20 nm after incubation of ganglioside-containing SUVs with αSyn^20, 48^. This comparison is qualitative, but further illustrates the strong curvature-generating capacity of membrane-bound αSyn. The tendency to form prolate vesicles in the present system is strongly enhanced under hypertonic conditions. No stomatocytes are observed, demonstrating that the response to an osmotic gradient differs qualitatively when protein binding is asymmetric. As in the case of symmetric binding, the smallest vesicles may remain unaffected. Under the applied osmotic pressure, the deformed vesicles reduce their volume to approximately 0.5, a condition that favors a prolate shape when the spontaneous curvature is positive (Figure 5).

### Deformation of giant vesicles

Eq. (2) predicts that the GUVs used in our experiment should collapse already a minute osmotic gradient. In practice, however, they remain stable (Figure 4c– f), consistent with previous reports^25, 49^. Vesicles with symmetrically bound αSyn behave similarly to protein-free vesicles, deforming from spherical to prolate shapes under sufficiently osmotic gradients. GUVs with αSyn bound only to the outer leaflet appear spherical in the absence of an osmotic gradient. Analysis of the corresponding SUVs indicates that outer-leaflet-only binding induces pronounced positive spontaneous curvature (Figure 1-2). Because *RH_0_* >> 6, Eq. (3) predicts that such vesicles should spontaneously collapse under an osmotic gradient. In practice, however, they largely retain a spherical shape and instead form tubular protrusions when exposed to osmotic stress (Figure 4). The radii of these protrusions lie below the optical resolution limit and therefore cannot be measured directly. These features most likely form to approach the spontaneous curvature of the asymmetric bilayer, which corresponds to a radius on the order of 1/*H_0_* = 8 nm. Since 1/*H_0_* is substantially smaller than the characteristic size (*A*/4π)^1/2^ of the GUVs, the parameter *C* in Figure 5 is much larger than unity, placing these vesicles clearly outside the parameter space investigated by Seifert et al.^44^.

There is substantial variation in the extent of the tubular protrusions across images, which may be partly attributed to the fact that only those oriented perpendicular to the imaging plane are clearly visible. As discussed above, osmotic balance is achieved through vesicle volume reduction, which we assume also applies to GUVs with protruding tubules despite their varied morphology. One way to describe vesicles undergoing tubulation is to consider the bilayer as partitioning into two distinct regions: one that retains an approximately spherical curvature, with a radius slightly smaller than that of the original vesicle, and another that forms highly curved tubular structures with radii much smaller than that of the GUV. This behavior is analogous to lateral phase separation and can be understood as a consequence of the geometric constraints imposed by the fixed total membrane area, *A*, and reduced internal volume, *V,* under the osmotic gradient. To reveal the mechanism underlying this “phase” separation, we consider a model in which the vesicle forms a combination of spheres of radius *R_s_* and cylinders of radius *R_c_* and length *L*. The relative stability of vesicles of these two geometries is assumed to be determined by the minimization of the curvature energy, Eq. (1), subject to the area and volume constraints (see supplementary material, section 4). For large values of the dimensionless spontaneous curvature and with an internal volume, *V*, reduced, for example, by a factor of two from the maximal volume, the bending energy is minimized by having a spherical envelop that encloses most of the volume, coexisting with a cylindrical segments of radius close to 2/*H_0_*, that accommodate the excess membrane area. The observation of multiple tubular protrusions, rather than a single tube, is interpreted as a kinetic effect arising during the application of the osmotic gradient, whereby tubes nucleate at multiple positions on the spherical membrane on application of the osmotic pressure.

The mechanistic reasoning behind tubule formation, based on the minimization of curvature energy, is carried out under the assumption of a conserved membrane topology, with no fragmentation and fission. According to Eq. (1), the global minimum of the curvature free energy corresponds to many vesicles with radii slightly smaller than 1/*H_0_*, provided that the saddle splay constant *κ̄* is negative, as is usually the case^30, 36^. This indicates that fission is be kinetically hindered.

## CONCLUSIONS

We develop a unified physical-chemistry framework that captures the mesoscopic consequences of αSyn–membrane interactions, consistently accounting for both symmetric and asymmetric binding across vesicles spanning a wide range of sizes. Our results show how anionic vesicles of different sizes deform in response to αSyn binding and osmotic stress. Bare vesicles and those with symmetric binding respond similarly to osmotic imbalance, whereas asymmetric binding leads to distinct deformation behavior.

For SUVs, with or without bound αSyn, the response to externally applied osmotic stress is quantitatively consistent with the Helfrich bending energy framework. The estimated bending rigidity of the bare bilayer is within experimental errors consistent with earlier studies^47^, whearas symmetric αSyn binding increases the rigidity by approximately a factor of two. When αSyn binds asymmetrically to the outer leaflet only, a spontaneous curvature is induced, and observations for SUVs indicate that the inverse spontaneous curvature is on the order of 8 nm. Vesicle size affects the response, with bare and αSyn-bound SUVs below roughly 30 nm in radius remaining spherical under osmotic imbalance, while larger SUVs deform. This size dependence is directly relevant to synaptic vesicles, which have radii of of 15-30 nm^50^ and are essential for neurotransmitter storage and release communication^51^. The size dependent deformation observed here therefore has implications for understanding vesicle mechanics under physiological conditions.

In contrast, the response of GUVs to osmotic stress does not follow the predictions of Eq. (2) and (3). This deviation, previously noted for bare bilayers, persists for bilayers with both symmetrically and asymmetrically bound αSyn. We tentatively attribute this discrepancy to free energy contributions from the thermal excitations of bending modes, which become particularly significant for GUVs due to the large number of modes.

## MATERIALS AND METHODS

### Materials

1,2-dioleoyl-sn-glycero-3-phosphocholine (DOPC), 1,2-dioleoyl-sn-glycero-3-phospho-L-serine (sodium salt) (DOPS) were purchased from Avanti Polar Lipids. 1,2-Dihexadecanoyl-sn-Glycero-3-Phosphoethanolamine (Oregon Green™ 488 DHPE) was purchased from Thermo Fisher Scientific Inc. Glucose (purity, ≥99.5%), chloroform (analytical grade, ≥ 99.8%), methanol (analytical grade, ≥99.9%) were purchased from Sigma-Aldrich. Milli-Q water was used in all the experiments.

### αSyn expression and purification

αSyn of human wild-type sequence, or with a N122C mutation, was expressed in *E. coli* from Pet3a plasmids with *E. coli*-optimized codons (purchased from Genscript, Piscataway, New Jersey). The wild-type protein was purified using heat treatment followed by ion-exchange and gel filtration chromatography, as previously described^52^. The N122C mutant was purified using the same protocol but with 1 mM dithiothreitol (DTT) included in all buffers. Each purified protein was stored as multiple identical aliquots at −20 °C. All experiments started with gel filtration of such aliquots on a 10 × 300 mm Superdex 75 column (GE Healthcare) to isolate fresh monomer in 10 mM MES buffer at pH 5.5.

### αSyn labelling

Lyophilized αSyn N122C mutant was dissolved in 6 M GuHCl with 10x molar excess of dithiothreitol (DTT) and incubated on ice for 1 h followed by SEC on 10 mm × 300 mm Superdex 75 column in 20 mM sodium phosphate buffer at pH 8.0. Monomeric αSyn was collected and supplemented with 1.5 molar equivalents of Alexa Fluor 647 maleimide from a concentrated stock in DMSO. αSyn and dye were incubated for 1 h at room temperature. Excess free dye and phosphate buffer were removed using gel filtration on a 10 mm × 300 mm Superdex 75 column in 10 mM MES, pH 5.5. Labeled αSyn was aliquoted in low-binding tubes and stored in the freezer until the beginning of each experiment.

### SUV preparation

Small unilamellar vesicles (SUVs) were prepared by extrusion using Avanti Mini Extruder (Avanti Polar Lipids). The desired volume of the lipid mixture in chloroform/methanol (9:1 volume ratio) was dried under vacuum overnight. The dried lipids film was then hydrated with 10 mM MES buffer (pH 5.5), or αSyn in the MES buffer (lipid to protein ratio of 200 or 100, L/P=200 or L/P=100), or with MilliQ water, the samples were left on stirring for 2 h at room temperature. Highly monodisperse SUVs were obtained by extruding 51 times through 100 nm pore size filters (polycarbonate membrane, Avanti 610005), that had been saturated with the lipids or αSyn with the lipids prior to use.

### GUV preparation

GUVs were prepared on indium tin oxide (ITO)-coated coverslips (30-60 Ohms/Sq, Sigma-Aldrich) by the electroformation method^53^ in a fluidic flow channel^54^. By using this fluidic flow channel, we can easily exchange solutions and also observe free vesicles that do not attach or sediment on surfaces, which excludes phenomena induced by surface adhesion. Stock solutions of DOPC with 30 mol% DOPS were prepared in chloroform/methanol (9:1 volume ratio) at a concentration of 2 mg/mL. To the lipid samples, 0.5 mol% the fluorescent lipid analogue Oregon Green488 (green) was added. To prepare GUVs, the ITO-coated coverslips were first cleaned with ethanol and dried by nitrogen gas. 10 *µ*L lipid solution was then deposited onto the conductive side of the ITO-coated coverslip and dried under vacuum overnight. The lipid coated coverslip was then mounted to the adhesive underside of a microchannel (Ibidi sticky-Slide VI 0.4). Another ITO-coated coverslip was attached to the top side of the microchannel with the conductive side towards sample solution. Next, conductive wires were used to connect the conductive sides of the two ITO-coated coverslips to the electrodes from the frequency generator. The vesicle with asymmetric αSyn binding was prepared by the addition of αSyn-647 (labelled at position 122 with Alexa Fluor 647, red) to the prepared DOPC/DOPS GUV sample where αSyn binds to the outer leaflet of the vesicle. To prepare the vesicle with symmetric αSyn binding, prior to the electroformation process αSyn-647 was added to the bulk solution. In particular, 140 *µ*L the MES buffer or 150 *µ*L αSyn in the MES buffer sample ([αSyn] = 12 nM) was added to the microchannel. The AC electric field (50 Hz, 10 V) was applied for 3 h to generate the GUVs. The GUVs were prepared at 37 °C. GUVs composed of DOPC and DOPS (DOPC/DOPS GUV, molar ratio 7:3) were prepared in 10 mM MES buffer (pH = 5.5).

### Cryo-TEM

The lipid concentration of all samples for cryo-TEM was 10 mM. The α-synuclein concentration was varied to obtain samples at different lipid to protein ratios (L/P=100 or L/P=200). The hypertonic osmotic condition was generated by the addition of glucose to the outside bulk solution (osmotic gradient was 12 mM). Specimens for cryo-TEM were prepared in an automatic plunge freezer system (Leica EM GP). The climate chamber temperature was kept at 21 °C, and relative humidity was ≥ 90 % to minimize loss of solution during sample preparation. The specimens were prepared by placing 4 μL solution on glow discharged lacey formvar carbon coated copper grids (Ted Pella) and blotted with filter paper before being plunged into liquid ethane at −180 °C. This results in vitrified specimens, avoiding component segmentation and rearrangement, as well as the formation of water crystals, thus preserving original microstructures. The vitrified specimens were then stored under liquid nitrogen until measured. The specimen was transferred by A Fischione Model 2550 cryo transfer tomography holder into the electron microscope, JEM 2200FS, equipped with an in-column energy filter (Omega filter), which allows zero-loss imaging. The acceleration voltage was set at 200 kV and zero-loss images were recorded digitally with a TVIPS F416 camera using SerialEM under low dose conditions with a 10 eV energy selecting slit in place. For each condition investigated the experiment was repeated at least 2 times.

### Confocal Laser Scanning Microscopy

After completing the GUV preparation, the GUVs were observed by CLSM. The preparation of GUVs and the CLSM observation were carried out at 37 °C. αSyn in the MES buffer was added to the sample of the bare DOPC/DOPS GUVs, the final concentration of αSyn in the fluidic flow channel cell was 12 nM. Hypertonic osmotic gradients were generated by adding glucose to the fluidic flow channel with the samples. Typically, 22 *µ*L of 100 mM glucose were added to the sample (150 *µ*L) to generate an osmotic gradient of 12 mM (0.3 atm). For proper mixing after injection, the fluidic flow channel cell was gently rotated several times. Due to the mixing, it was typically not possible to image the same vesicle at all steps of the experiments, and all figures therefore show representative images for the different conditions. After this, the two wells of the fluidic channel were sealed by parafilm to prevent water evaporation. The sample was then observed using CLSM. For each system the experiment was repeated at least 3 times.

## ASSOCIATED CONTENT

### Supporting Information

Calculation of vesicle membrane area and volume of different shapes (Eq. S1-14), optimal membrane curvature energy at given area, enclosed volume and topology (Eq. S15-21), aspect ratio between the long (LL) and short axis (LS) of prolate DOPC/DOPS at isotonic and hypertonic osmotic condition for vesicles of different sizes, confocal images of multilamellar vesicles formed when prepare the DOPC/DOPS giant vesicles in the presence of αS protein (PDF)

## AUTHOR INFORMATION

Katarzyna Makasewicz — Division of Physical Chemistry, Department of Chemistry, Lund University, SE 22100 Lund, Sweden; Institute of Materials, École Polytechnique Fédérale de Lausanne (EPFL), Lausanne 1015, Switzerland;

George Attard — Division of Physical Chemistry, Department of Chemistry, Lund University, SE 22100 Lund, Sweden;

Sara Linse — Biochemistry and Structural Biology, Department of Chemistry, Lund University, Lund SE 22100, Sweden;

Håkan Wennerström — Division of Physical Chemistry, Department of Chemistry, Lund University, SE 22100 Lund, Sweden;

## Corresponding Author

Xiaoyan Liu — Key Laboratory of Applied Surface and Colloid Chemistry (Ministry of Education), School of Chemistry and Chemical Engineering, Shaanxi Normal University, 710062 Xi’an, China; orcid.org/0009-0003-3316-9347;

Emma Sparr — Division of Physical Chemistry, Department of Chemistry, Lund University, SE 22100 Lund, Sweden; orcid.org/0000-0001-8343-9657;

## Author Contributions

X.L. and E.S. designed the research. X.L. performed confocal microscopy and cryo-TEM experiments. K.M. prepared αSyn protein sample, X.L., K.M. G.A., S.L., H.W. and E.S. analyzed and interpreted the experimental data and wrote the paper.

## Notes

The authors declare no competing financial interest.

## ACKNOWLEDGMENT

We thank Katja Bernfur for assistance with and supervision of αSyn expression, purifcation and labelling. We gratefully acknowledge financial support from the Knut and Alice Wallenberg Foundation (project grant KAW 2014.0052), the Swedish Research Council VR (2019-05296 and 2015-00143). X.L. acknowledges financial support from the National Natural Science Foundation of China (NSFC) (22472092), Natural Science Basic Research Program of Shaanxi (Program No. 2024JC-ZDXM-09). This work benefited from the collaborative scientific environment and interdisciplinary exchange within the COMMONS Center of Excellence (2022-06641_VR, Swedish Research Council).

