## Supplementary material for "Vesicle deformation driven by α-Synuclein binding and osmotic stress": 11

*Corresponding author’s email: xiaoyanliu@snnu.edu.cn, emma.sparr@chem.lu.se


### 1. Membrane area and volume of vesicles of different shape

**1.1** The area and the volume of the spherical vesicle was calculated by:

$$A_s = 4\pi r^2 \qquad \text{(Eq.S1)}$$

$$V_s = \frac{4}{3}\pi r^3 \qquad \text{(Eq.S2)}$$

where r is radius of the spherical vesicle.

**1.2** The area and the volume of the prolate vesicles was calculated by:

$$A_p = \frac{\pi L_S^2}{2}\left(1 + \frac{L_L}{L_S e}\arcsin e\right); \quad e \equiv \sqrt{1 - \frac{L_S^2}{L_L^2}} \qquad \text{(Eq.S3)}$$

$$V_p = \frac{1}{6}\pi L_L {L_S}^2 \qquad \text{(Eq.S4)}$$

where $L_s$ is length of the short axis, $L_L$ is length of the long axis of the prolate vesicle.

**1.3** For bowl/double rings vesicles the membrane area of was calculated by:

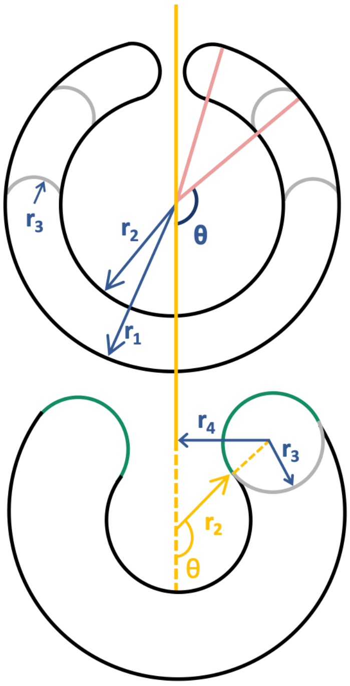


Total area $A_T$ is

$$A_T = A_1 + A_2 + A_3 \qquad \text{(Eq.S5)}$$

$$\lambda = \frac{\theta}{180^\circ} \qquad \text{(Eq.S6)}$$

$$A_1 = \lambda 4\pi r_1^2 \qquad \text{(Eq.S7)}$$

$$A_2 = \lambda 4\pi r_2^2 \qquad \text{(Eq.S8)}$$

$$A_3 = \frac{1}{2} 4\pi^2 r_3 r_4 \qquad \text{(Eq.S9)}$$

$$r_1 = r_2 + 2r_3 \qquad \text{(Eq.S10)}$$

$$r_3 = \frac{1}{2}(r_1 - r_2) \qquad \text{(Eq.S11)}$$

$$r_4 = \frac{1}{2}(r_1 + r_2)\sin(180 - \theta) \qquad \text{(Eq.S12)}$$

$$\sin(180 - \theta) = \frac{r_4}{r_2 + r_3} \qquad \text{(Eq.S13)}$$

**2.** Average membrane area per vesicle

$$A = \frac{sum\ (A_s + A_P + A_T)}{N} \qquad \text{(Eq.S14)}$$

where *N is total number of vesicles.*

### **3.** Electrostatic internal monolayer – monolayer interaction balancing the osmotic stress-the SUV case

Upon osmotic stress the external pressure can be balanced by the bilayer-bilayer interaction close to contact. The solute ions from the MES buffer at pH 5.5 is 1.8 mM, the Debye length is around 7 nm, the measured distance between the internal monolayers is 16 nm (Figure 3a). Since a fraction of the lipids are charged, there is an electrostatic repulsive interaction balancing the osmotic at an estimated distance of 9 nm.

### 4. Optimal membrane curvature energy at given area, enclosed volume and topology.

When spherical vesicles are exposed to an external osmotic stress, they deform under conditions given by Eqs. 2 and 3. Osmotic equilibrium is then obtained at a volume when the osmotic pressure due the enclosed buffer matches the external osmotic pressure. The new volume is

$$V = \alpha V_0 \quad \text{(Eq.S15)}$$

The area A is conserved and, neglecting the effect of thermal bending modes, the radius of the original sphere is

$$R_0 = (A_0/4\pi)^{1/2} \quad \text{(Eq.S16)}$$

When the volume is reduced the system can respond in two qualitatively different ways. One mode is to maintain a continuous variation in the curvature leading to deformations of for example ellipsoidal shapes. The calculations by Seifert leading to Figure 5 is based on such an analysis. The other alternative is that one has a transformation to a structure with locally discontinuous changes in the curvature, apart from a small transition zone. This case is analysed below.

Assume that we have $i$ different connected compartments. The curvature energy $E_b^i$ for each compartment $i$ is given by the Helfrich expression Eq. 1 and the total bending energy is

$$E_b^{tot} = \sum_i E_b^i + E_{def} \quad \text{(Eq.S17)}$$

Here the last term denotes the energy associated with the connection between compartments. The conservation of area constraint is

$$A_0 = \sum_i A_i \quad \text{(Eq.S18)}$$

and the volume constraint is

$$\alpha V_0 = \sum_i V_i \quad \text{(Eq.S19)}$$

Here $V_i$ is the volume enclosed by compartment $i$.

There is no restriction of the area to volume ration for the individual compartments. Then the curvature energy is, at given are to volume ration, minimized by a uniform membrane curvature. Such a condition can, except for edge effects, be realized both by spheres and cylinders. The conditions Eqs. S18 and S19 can then be realized in two different ways. One alternative is to have only spheres, and the other possibility is to have a sphere and a cylinder. Rather than solving the general optimization problem consider the special case when the spontaneous curvature is small so that

$$V \gg 4\pi H_0^{-3}/3 \quad \text{(Eq.S20).}$$

Then the curvature energy contribution favours highly curved compartments, but they contain little internal volume. To satisfy the volume constraint one can have one larger sphere with radius

$$R_1 \approx (3V/4\pi)^{1/3} \quad \text{(Eq.S21)}.$$

The corresponding area is $4\pi R_1^2$ and the remaining area is located at compartments with minimum curvature energy. There are then two alternatives. One is having n spheres, appearing like “blisters” with radius $H_0^{-1}$ on the large sphere. The other alternative is one cylinder with radius $1(2H_0)^{-1}$ and a length to match the area condition. The volume enclosed by these compartments is negligible at the condition given by Eq. S20. The “blisters” and cylinder alternatives differ in curvature energy only by the contribution from the defects. For the cylinder there is one defect at each end, while for blisters there is one at the contact with the large sphere. When the required number of blisters is large the cylinder alternative is the most favourable alternative.

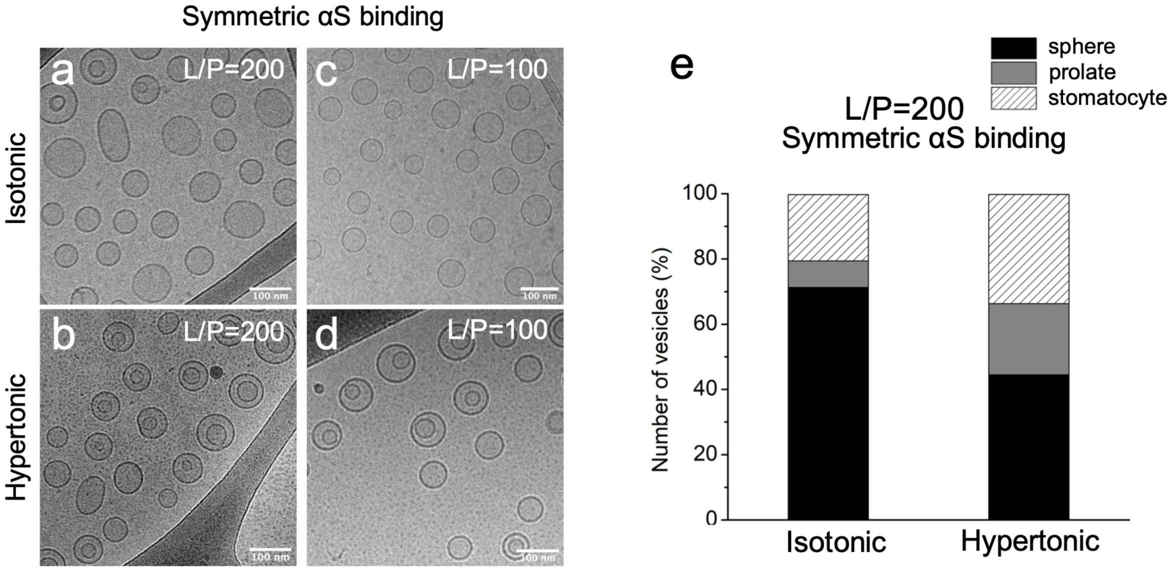


**Figure S1.** Cryo-TEM images of DOPC/DOPS vesicle with symmetric αS binding to both the inner and outer leaflets with lipid to protein ratio of 200 (a, b) and 100 (c, d) in the isotonic and the hypertonic osmotic gradient of 0.3 atm. Shape distribution of DOPC/DOPS small vesicle with αS binding to both the inner and outer leaflets (symmetric αS binding, L/P 200) in the isotonic and the hypertonic osmotic gradient of 0.3 atm (e). 200 vesicles were included in the analysis.

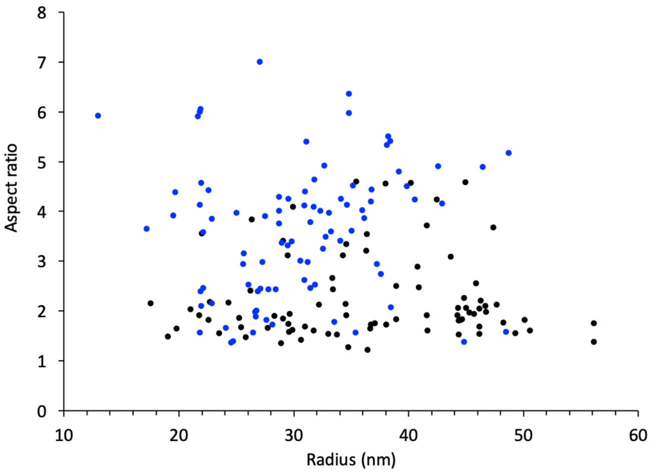


**Figure S2.** Aspect ratio between the long ($L_L$) and short axis ($L_S$) of prolate DOPC/DOPS with asymmetric αS binding vesicles in the isotonic (black symbols) and hypertonic (0.3 atm, blue symbols) osmotic condition for vesicles of different sizes. Assuming that the membrane area is unchanged upon deformation, the corresponding radius of the original spherical vesicles was then calculated. The membrane area of the prolate vesicles were calculated using Eq. S3.

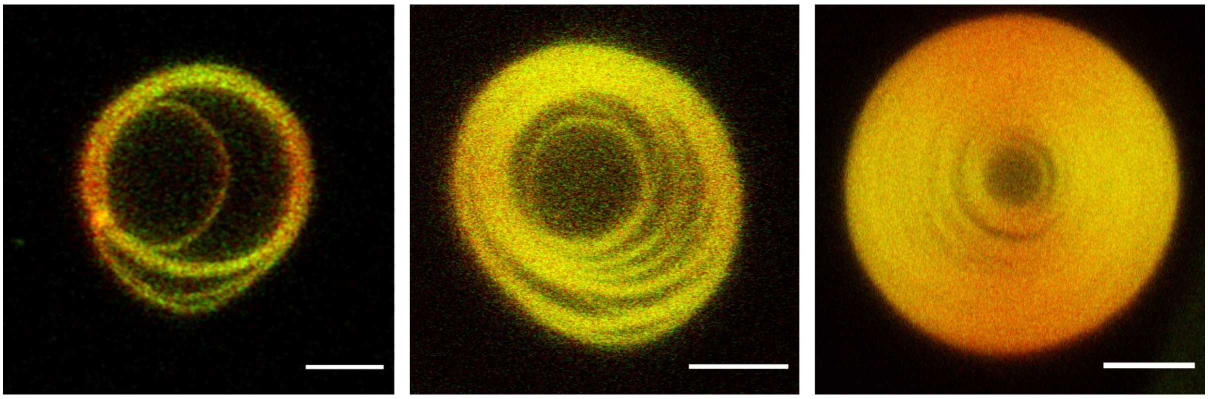

**Figure S3.** Examples of multilamellar vesicles formed when prepare the DOPC/DOPS giant vesicles in the presence of αS protein. Scale bare represent 5 µm.

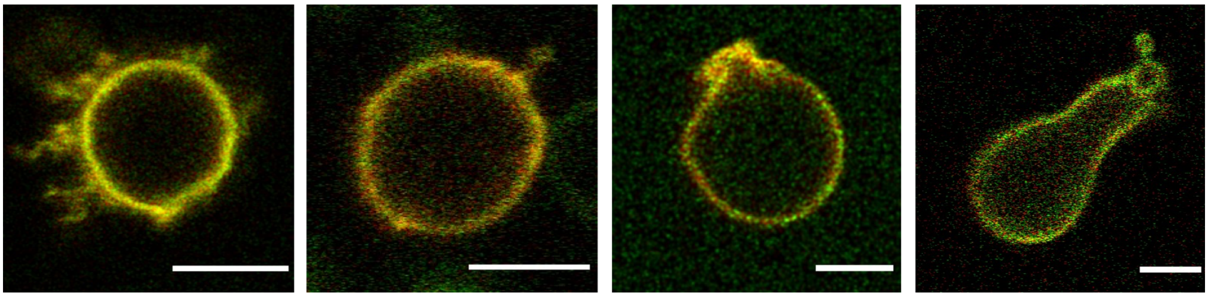

**Figure S4.** Examples of GUVs composed of DOPC and DOPS (DOPC/DOPS, molar ratio 7:3) with asymmetric αS binding exposed to the osmotic gradient of 0.3 atm. The temperature was kept constant at 37 °C. The scale bars represent 5 µm.

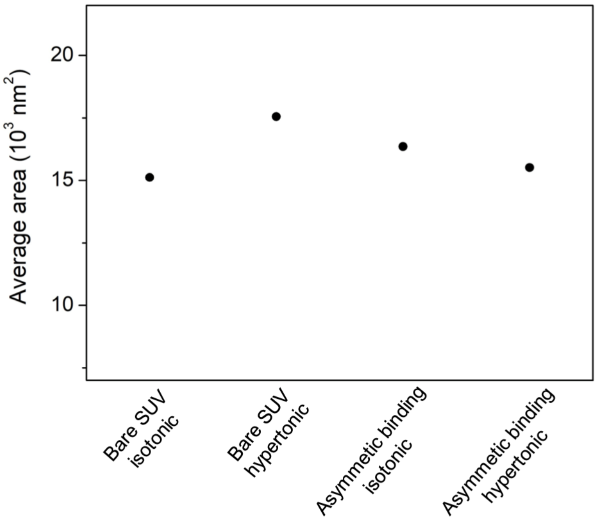


**Figure S5**. Average area of membrane per object of the bare SUV and the SUV with asymmetric αS protein binding in the isotonic and hypertonic osmotic condition. For each case 200 SUVs were included for the calculation and they were prepared from same vesicle solution.
